# How much does cell state matter for regulatory genome segmentation? A leak-free benchmark with transcriptome-weighted label baselines

**DOI:** 10.64898/2026.12.04.771453

**Authors:** Saugat Pandey

**Affiliations:** Furman University, Greenville, SC, USA

**Keywords:** regulatory elements, genome annotation, semantic segmentation, benchmark, cell type specificity, cCRE, data leakage, transcriptome

## Abstract

Sequence-based genome annotators such as SegmentNT predict regulatory elements as if they were the same in every cell, whereas the ENCODE registry classifies each candidate cis-regulatory element separately in every biosample. Here we quantify what this mismatch costs and what a cell-aware method has to beat. We built a benchmark from 162 fully classified ENCODE v4 biosamples (64 ontology terms) that combines SegmentNT’s chromosome split with a paralog-based homology purge, holds out biosamples by ontology term or by organ, and uses the ontology term as the unit of statistical inference. Genome-wide, a perfect reproduction of the registry union labels would reach a term-averaged Matthews correlation coefficient (MCC) of only 0.14 for enhancer-like and 0.19 for accessible elements in an individual biosample. Predictors that never read DNA do much better. A constitutive prior reaches 0.46 and 0.58. A similarity-weighted vote over the transcriptionally nearest profiled biosamples (RNA kNN) reaches 0.56 and 0.67 when whole ontology terms are held out, an improvement over the prior of +0.10 and +0.09 (Holm-adjusted p < 0.0001 for both channels). RNA kNN also exceeds a cell-agnostic oracle bound, which approximates the best answer that can be shared by all cell states, including when whole organs are held out. Its advantage persists when biosamples from the same donor are also held out and disappears when the transcriptome similarities are permuted. As an example of use, a transcriptome-conditioned segmentation model trained at reduced compute appeared to improve on a prompt-free model, but a model trained on shuffled prompts matched it. We release the splits, labels, predictors and evaluation code, and propose that cell-aware regulatory annotators report results against RNA kNN, the cell-agnostic oracle bound and a shuffled-prompt control.

## Introduction

Most functional elements of the human genome are regulatory, and their activity depends on the cell. The same enhancer sequence can be active in hepatocytes and silent in neurons. The ENCODE registry of candidate cis-regulatory elements (cCREs) records this dependence explicitly. It is built from DNase hypersensitivity, H3K4me3, H3K27ac and CTCF data across more than a thousand biosamples, and it classifies every element separately in every biosample in which it was assayed (ENCODE Project Consortium et al., 2020; Meuleman et al., 2020).

Sequence-based genome annotators have mostly set this dimension aside. SegmentNT framed annotation as multi-label semantic segmentation, combining the Nucleotide Transformer (Dalla-Torre et al., 2025) with a U-Net head (Ronneberger et al., 2015) to label 14 element classes at single-nucleotide resolution (de Almeida et al., 2025). Most gene-structure classes were predicted accurately. Regulatory classes were among the weakest, with a test Matthews correlation coefficient (MCC) below 0.1 for CTCF-bound sites and of 0.19–0.27 for enhancers (SegmentNT-10kb), and most of their errors were whole missed elements rather than misplaced boundaries (de Almeida et al., 2025). Signal-track models such as Enformer (Avsec et al., 2021), Borzoi (Linder et al., 2025) and AlphaGenome (Avsec et al., 2026) do model cell type, but only for the cell types in their training panels, and they output continuous tracks rather than element annotations. Models that combine sequence with gene expression to predict accessibility in unseen cell types (Nair et al., 2019; Gao et al., 2024) show that the transcriptome carries information about chromatin state. They were evaluated on genomic bins or signal values, however, and not against simple predictors that never read DNA.

Two quantities are therefore missing for regulatory segmentation. The first is the cost of the label definition. A model trained on the registry union (“active in at least one biosample”) is evaluated, explicitly or implicitly, by users who want to know what is active in their cell type. How much accuracy is lost through this mismatch alone? The second is the reference a cell-aware model must beat. Lookup predictors that copy labels from a profiled biosample, or average activity across biosamples, can be very accurate on the reference genome. A sequence model that does not beat them adds little there, although it may still be useful for sequences that have never been assayed. This concern is not new. In cross-cell-type imputation of epigenomic tracks, signals from the most similar profiled samples (Ernst & Kellis, 2015) or the average activity across samples are strong predictors, and the average-activity baseline outperformed many published models (Schreiber et al., 2020a; Schreiber et al., 2023). Tensor-factorisation and deep-learning imputation methods were developed partly in response (Schreiber et al., 2020b). These lessons have not been carried over to sequence-based segmentation, where models are usually compared only with other sequence models. Evaluating such comparisons also requires care with data leakage, which is a recurrent source of over-optimistic results in machine learning for genomics (Whalen et al., 2022; Kapoor & Narayanan, 2023).

Here we provide both quantities, together with a leak-free benchmark. We combine SegmentNT’s chromosome split with a paralog-based homology purge, hold out biosamples by ontology term and by organ system, and treat the ontology term as the unit of statistical inference. We describe how much regulatory activity is specific to a cell state, measure the accuracy ceiling imposed by union labels, and evaluate label-only predictors under three biosample hold-out schemes. Among these predictors, a simple similarity-weighted vote over the transcriptionally nearest biosamples exceeds a cell-agnostic oracle bound on held-out cell types and organs, and this advantage disappears when transcriptome similarities are permuted. Finally, we use the benchmark to evaluate a transcriptome-conditioned segmentation model trained at reduced compute, and show that its apparent benefit over a prompt-free model disappears against a shuffled-prompt control. We release the splits, labels, predictors and evaluation code.

## Materials and methods

### Regulatory labels

We used ENCODE v4 biosample-resolved cCRE annotation sets for untreated biosamples (ENCODE portal, queried on 2 December 2026). Column 10 of each set gives the biosample-specific class and column 11 the completeness flag. We mapped classes to four channels: promoter-like (PLS ← PLS), enhancer-like (ELS ← pELS ∪ dELS), CTCF-bound (CTCF ← CA-CTCF ∪ CTCF-bound flag) and chromatin-accessible (CA ← every class except Low-DNase and TF-only). We call a set fully classified when DNase, H3K4me3, H3K27ac and CTCF were all assayed, so that all four channels are observed. Union labels are the SCREEN v4 registry mapped in the same way. Labels were stored as a bit-packed (biosample × cCRE × channel) matrix over registry coordinates (2,348,854 elements). Analyses used autosomes and chromosome X (2,345,453 elements); chromosome Y was excluded because activity there depends on donor sex.

### Transcriptome profiles

For each biosample we averaged up to four ENCODE RSEM gene quantification files (total or polyA+ RNA-seq, GRCh38) of the same ontology term, preferring files from the same donor. Profiles were transformed to log(1 + TPM) over the 2,048 most variable genes among the biosamples available to a predictor (mean TPM ≥ 1) and z-scored with statistics from those biosamples only. Similarity between two biosamples is the Pearson correlation of their z-scored profiles. Of the 163 fully classified sets, 162 had a usable transcriptome; these 162 sets from 64 ontology terms form the panel analysed below.

### Leakage control

#### Genomic axis

Following SegmentNT, chromosomes 20 and 21 are test chromosomes, chromosome 22 is the validation chromosome and all others are training chromosomes. Test windows overlapping any gene with an Ensembl paralog (Martin et al., 2023) on a training or validation chromosome, and validation windows overlapping genes with paralogs on training chromosomes, are removed. The Ensembl 116 archive was used because the release-110 BioMart was unavailable. The purge affects 533 of 1,609 test genes and removes 36% of N-free 3-kb test windows (22,258 of 34,554 windows kept on average over tilings).

#### Biosample axis

Annotation sets are split by ontology term, so all sets of a term belong to the same partition. Terms annotated to three organs chosen in advance (pancreas, thyroid gland and spleen) form the test_far partition. The remaining terms were split 75/10/15% into training, validation and test_near with a fixed seed. Terms owning fully classified sets were allocated separately, so that held-out partitions received their share of them. Among fully classified sets with a transcriptome, the partitions contain 99 sets from 36 terms (training), 16 from 6 (validation), 29 from 15 (test_near) and 18 from 7 (test_far). The split function asserts that no term is shared between partitions.

### Hold-out schemes for label-only predictors

Label-only predictors use no DNA sequence, so they can be evaluated genome-wide and under several biosample hold-out schemes. For each held-out set, the *pool* is the set of biosamples whose labels and transcriptomes a predictor may use.

1. **Pre-specified split.** The pool is the training partition; the evaluated sets are test_near and test_far.
2. **Leave-one-term-out (LOTO).** Each of the 64 ontology terms is held out in turn; the pool is every set of another term. Every biosample is evaluated exactly once.
3. **Leave-one-organ-out (LOOO).** Sets are grouped by their first UBERON organ annotation (sets without one are grouped by term). Each group is held out in turn, and the pool excludes every set that shares any organ annotation, or the ontology term, with the held-out group.
4. **Donor-excluded LOTO.** As LOTO, but the pool also excludes every set that shares a donor with any held-out set. Many ENCODE tissue biosamples come from the same few donors (90 of the 162 sets share a donor with a set of another term; one donor contributes 15 sets), so donor or batch effects could make the labels of different terms more similar than they would be for a new individual. This scheme was added after the main results (see Protocol history).

### Label-only predictors

1. **Registry union.** The union label itself is the prediction. A model that reproduced the union labels perfectly would obtain this score.
2. **Constitutive prior.** The activity frequency of each element in the pool, called positive above a threshold. The threshold is tuned on the pool by leave-one-set-out, maximising the term-averaged MCC.
3. **Random biosample.** The labels of a randomly chosen pool set (expected MCC over 25 draws). This is a label-level control for transfer from an arbitrary profiled biosample.
4. **Metadata vote.** The fraction of pool sets with the same biosample classification and at least one shared organ annotation (or, if there are none, the same classification only) in which the element is active, thresholded. This is a control for information available from biosample annotation without a transcriptome.
5. **RNA nearest neighbour.** The labels of the pool set with the most similar transcriptome (a transfer baseline).
6. **RNA kNN (proposed).** A similarity-weighted vote over the *k* most similar pool sets, *s*(*e*) = ∑_*j*_ *w*_*j*_ *y*_*j*_(*e*), where *y*_*j*_(*e*) is the label of element *e* in neighbour *j*, *r*_*j*_ is its transcriptome correlation with the target, and the weights are *w*_*j*_ ∝ exp(*r*_*j*_/*τ*) (or uniform), normalised to sum to one. An element is called positive when *s*(*e*) ≥ *θ*.
7. **Permuted kNN (control).** RNA kNN with identical *k*, τ and θ, but with the similarity values permuted across pool sets (mean over three permutations). Any advantage of RNA kNN over this control can be attributed to transcriptome similarity rather than to averaging many label sets.
8. **Cell-agnostic oracle.** The activity frequency over all 162 sets, including the evaluated set, with the single threshold that maximises the mean MCC. Because it uses the evaluated labels, it is not a deployable method. Because a shared answer that ranks elements by how often they are active is the natural optimum for a single answer given to every cell state, we use this oracle as an approximate upper bound for cell-agnostic predictors; it is exact only within the family of frequency-threshold predictors.

The hyperparameters of RNA kNN (*k* ∈ {1, 3, 5, 10, 20, 40, 80}; τ ∈ {uniform, 0.1, 0.03}; θ ∈ {0.02, 0.04, …, 0.98}) and the metadata-vote threshold were tuned separately for each channel by leave-one-term-out within the original training and validation partitions only. They were then frozen and applied unchanged in all schemes. Because the LOTO and LOOO schemes re-use training and validation biosamples as held-out sets, their kNN estimates may be slightly optimistic; the pre-specified split is free of this effect.

### Metrics and statistical analysis

For each biosample and channel we computed the MCC over nucleotides, weighting each cCRE by its length and counting all non-N bases outside registry elements (2,284,705,857 bp) as true negatives (Chicco & Jurman, 2020). Sets of the same ontology term are not independent, so the ontology term is the unit of inference: set-level values were averaged within each term, and terms were averaged with equal weight. Paired differences between predictors were assessed with a hierarchical bootstrap (10,000 resamples of terms, then of sets within each drawn term). We report the term-level mean difference (Δ), its 95% percentile interval and a two-sided bootstrap p-value; p < 0.0001 indicates that no resample crossed zero. The primary comparison, declared before the cross-validated analysis was run, was RNA kNN versus the constitutive prior in the LOTO scheme for ELS and CA, with Holm correction across the two channels. All other comparisons are secondary and reported without correction. ELS and CA were designated primary channels on 3 December 2026, before any model was evaluated on real data, because a label-only analysis showed that PLS and CTCF behave largely constitutively (see Protocol history).

#### Sample size

The sample size was not chosen by a power calculation but was fixed by data availability: all fully classified ENCODE v4 sets with a matched transcriptome. Following Lakens (2022), we justify it by the precision obtained: in the LOTO scheme (64 terms), the 95% interval half-widths of differences between RNA kNN and the prior, permuted kNN, metadata vote or oracle range from 0.007 (PLS) to 0.031 MCC, and are 0.024 and 0.024 for the primary comparison in ELS and CA. Differences involving the single nearest neighbour are less precise (half-widths up to 0.055). The pre-specified test_far partition (7 terms) has low precision, which is why we added the LOTO and LOOO schemes.

#### Robustness analyses

To check that the results do not depend on the threshold, we also computed the bp-weighted average precision (AP) of the continuous scores of RNA kNN, the prior frequency and permuted kNN (two permutations), with background bases as negatives scored zero. AP is reported for ELS and CA only, because one set has no PLS or CTCF elements. We assessed sensitivity to the number of neighbours (*k* ∈ {5, 10, 20, 40, 80}, τ = 0.1) and to the weighting (*k* = 40 with uniform weights), and repeated the LOTO comparison on the 47 sets (22 terms) of the test_near and test_far partitions, which were never used for tuning. Hyperparameters were not re-tuned for any of these analyses.

### Chromosome-wide and window-level replication

For comparability with our earlier analysis, the four original predictors (union, prior, nearest neighbour, oracle computed within the evaluated partition) were also evaluated on chromosomes 20–22 alone (all 409 untreated sets with DNase data for descriptive statistics), and on 8,000 randomly drawn homology-purged 3-kb test windows, where MCC was computed from 200-bin score histograms (24 Mb per biosample).

### Transcriptome-conditioned segmentation pilot

We trained a conditional segmentation model (CondSeg) to illustrate how the benchmark should be used for sequence models.

#### Model

Embeddings of the NT-v2 500M multispecies model (Dalla-Torre et al., 2025) were computed once, frozen and reduced by incremental principal component analysis to 448 dimensions (86.6% of variance, fitted on 1,000 training windows). A U-Net trunk (1,024 and 2,048 channels) feeds a genic head, which predicts nine gene-structure channels and ignores the prompt, and a conditional decoder (256 and 512 channels), which predicts the four regulatory channels. The decoder is modulated by the transcriptome through FiLM layers (Perez et al., 2018) and cross-attention to eight cell tokens. A learned null prompt stands for the registry-union target. The model has 46 million trainable parameters.

#### Training

20,000 training-chromosome windows of 3 kb; 4,000 steps of 16 windows × 4 biosample prompts; AdamW with learning rate 3 × 10^−4^ and 200 warm-up steps; gradient clipping at 1.0; focal loss with γ = 2 (Lin et al., 2017); null prompt with probability 0.15. The checkpoint was selected on chromosome 22 windows × validation biosamples.

#### Variants

CondSeg (transcriptome prompt); Marginal (identical network trained only with the null prompt, i.e. the union task); A4, shuffled prompt (training prompts permuted across biosamples, true prompt at evaluation); A2, learned biosample identity (one-hot identity in place of the transcriptome). Seeds: CondSeg 0–2, Marginal 0–1, A4 0–2, A2 0.

#### Evaluation

The 8,000 purged test windows and the hierarchical bootstrap described above. MCC used a fixed threshold of 0.5; the area under the precision–recall curve (auPRC) is threshold-free.

#### Hardware

All analyses ran on one Apple M2 Pro laptop (16 GB). Training used the Metal (MPS) backend of PyTorch 2.2, after we identified and fixed incorrect input gradients of `Conv1d` for non-contiguous gradient tensors on this backend (Supplementary Note 1).

### Visualisation

Figures show distributions rather than summary error bars wherever possible: individual ontology terms are plotted behind each summary, and paired differences are shown as half-eye plots of the bootstrap distribution with 66% and 95% intervals (Kay et al., 2016; Kay, 2024). Colours follow the Okabe–Ito palette.

### Protocol history

The study was designed as a methods paper testing whether transcriptome conditioning improves sequence-based regulatory segmentation. Three changes were made, in this order, and all are recorded with dates in the project plan deposited with the code. (i) On 3 December 2026, before any model was trained on real data, the label-only analysis showed that PLS and CTCF behave constitutively; the primary endpoints were narrowed to ELS and CA. (ii) After the reduced-compute pilot, the full-scale model experiment was judged infeasible on the available hardware (an estimated four months for the planned first training stage), and the study was reframed around the benchmark and label-only analyses. (iii) The genome-wide cross-validated analysis, the random, metadata and permuted-kNN controls, the RNA kNN predictor and additional pilot seeds were then added to address the low precision of the pre-specified test_far partition. The first version of the cross-validated analysis, run without the permuted-kNN control and with *k* ≤ 40, is deposited alongside the final version. (iv) On 4 December 2026, after an internal pre-submission review, we added the donor-excluded LOTO scheme, the threshold-free AP comparison, the sensitivity analysis for *k* and the weighting, and the restriction to sets never used for tuning, all with frozen hyperparameters. No analysis was dropped.

## Results

### Most regulatory activity is specific to a cell state

We first describe how the registry labels relate to the labels of individual biosamples on chromosomes 20–22 (Figure 1). A single biosample uses a small fraction of the registry. In a typical tissue, 2.3% of the nucleotides covered by registry enhancer-like elements are enhancer-like (interquartile range 1.7–3.6%), and 6.0% of registry accessible nucleotides are accessible (Figure 1B). Promoter-like elements behave differently: 38% of their nucleotides are active in a typical tissue.

**Figure 1.**
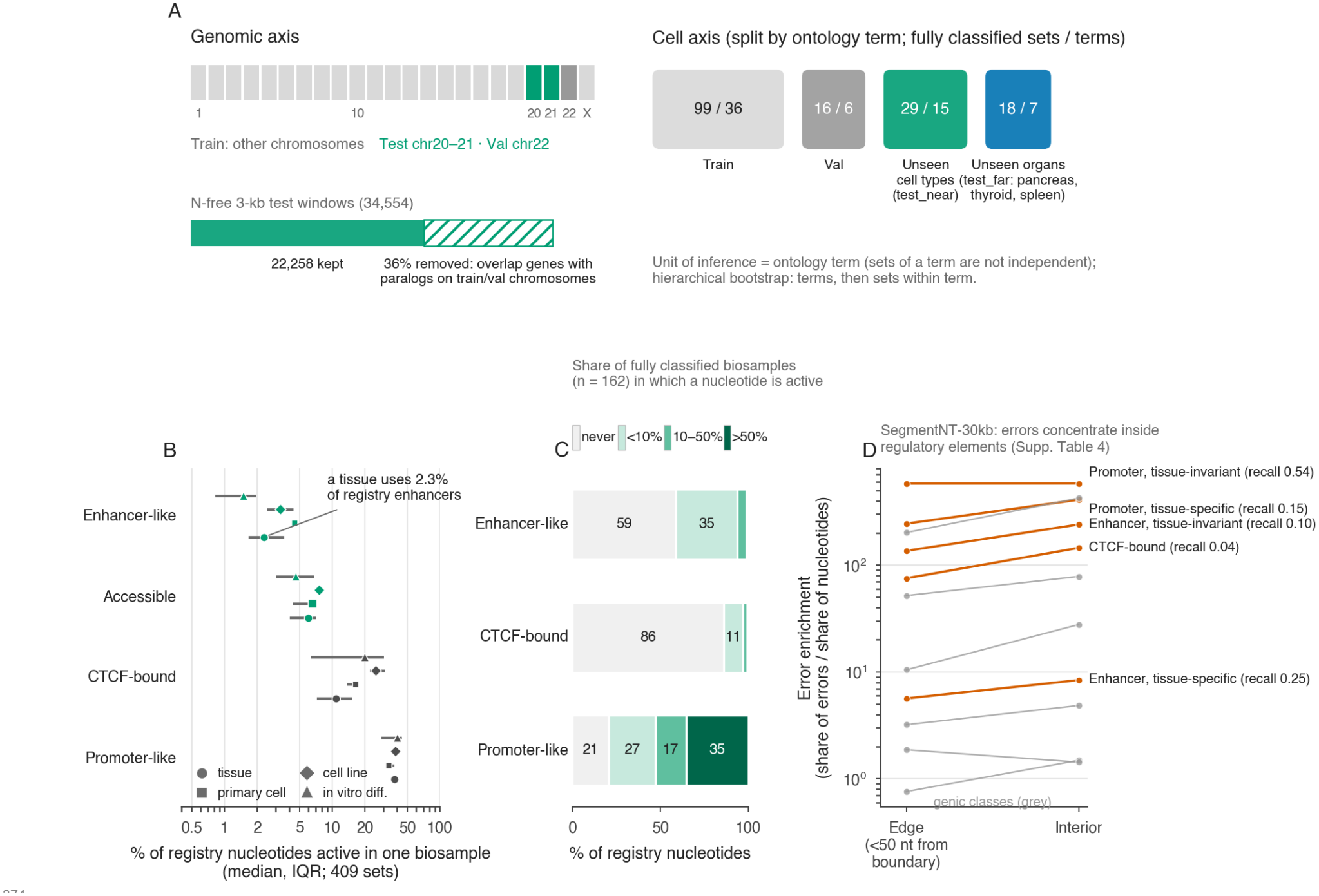
Regulatory activity is largely specific to a cell state. (A) Benchmark design. Annotation sets are split by ontology term (training, validation, test_near) with three organs reserved in advance (test_far), and genomic windows are split by chromosome with a paralog-based homology purge. The ontology term is the unit of inference. (B) Percentage of registry nucleotides of each channel that are active in a single biosample, on chromosomes 20–22 (409 untreated biosamples; median and interquartile range by biosample class). (C) Share of the 162 fully classified biosamples in which each registry nucleotide is active. (D) Error enrichment of SegmentNT-30kb at element edges and interiors, redrawn from Supplementary Table 4 of de Almeida et al. (2025); regulatory classes (coloured) have low recall and errors concentrated in element interiors.

Across the 162 fully classified biosamples, 59% of registry enhancer-like nucleotides are never enhancer-like and a further 35% are enhancer-like in fewer than 10% of biosamples. Only 1% are active in more than half of them (Figure 1C). By contrast, 35% of promoter-like nucleotides are active in more than half of the biosamples. The median Jaccard similarity of enhancer-like elements between two tissues is 0.22. These descriptive results agree with the error anatomy reported for SegmentNT, whose regulatory errors are concentrated in element interiors, consistent with whole elements being missed rather than mislocalised (Figure 1D; de Almeida et al., 2025).

### Union labels impose a low ceiling for any single biosample

If a model reproduced the registry union perfectly, how well would it describe one biosample? We evaluated the union labels themselves against each biosample’s labels, genome-wide and with each ontology term held out in turn (Figure 2A). The term-averaged MCC of this ceiling is 0.14 for enhancer-like, 0.19 for accessible, 0.03 for CTCF-bound and 0.62 for promoter-like elements (Table 2). For enhancers, this ceiling is lower than the MCC that SegmentNT-10kb achieved on the union task itself (0.19–0.27; de Almeida et al., 2025): a perfect union predictor would describe a single biosample less well than SegmentNT describes the union. A union-trained model, however accurate on the union task, cannot describe a particular cell type well, because most union elements are inactive in any given biosample.

**Figure 2.**
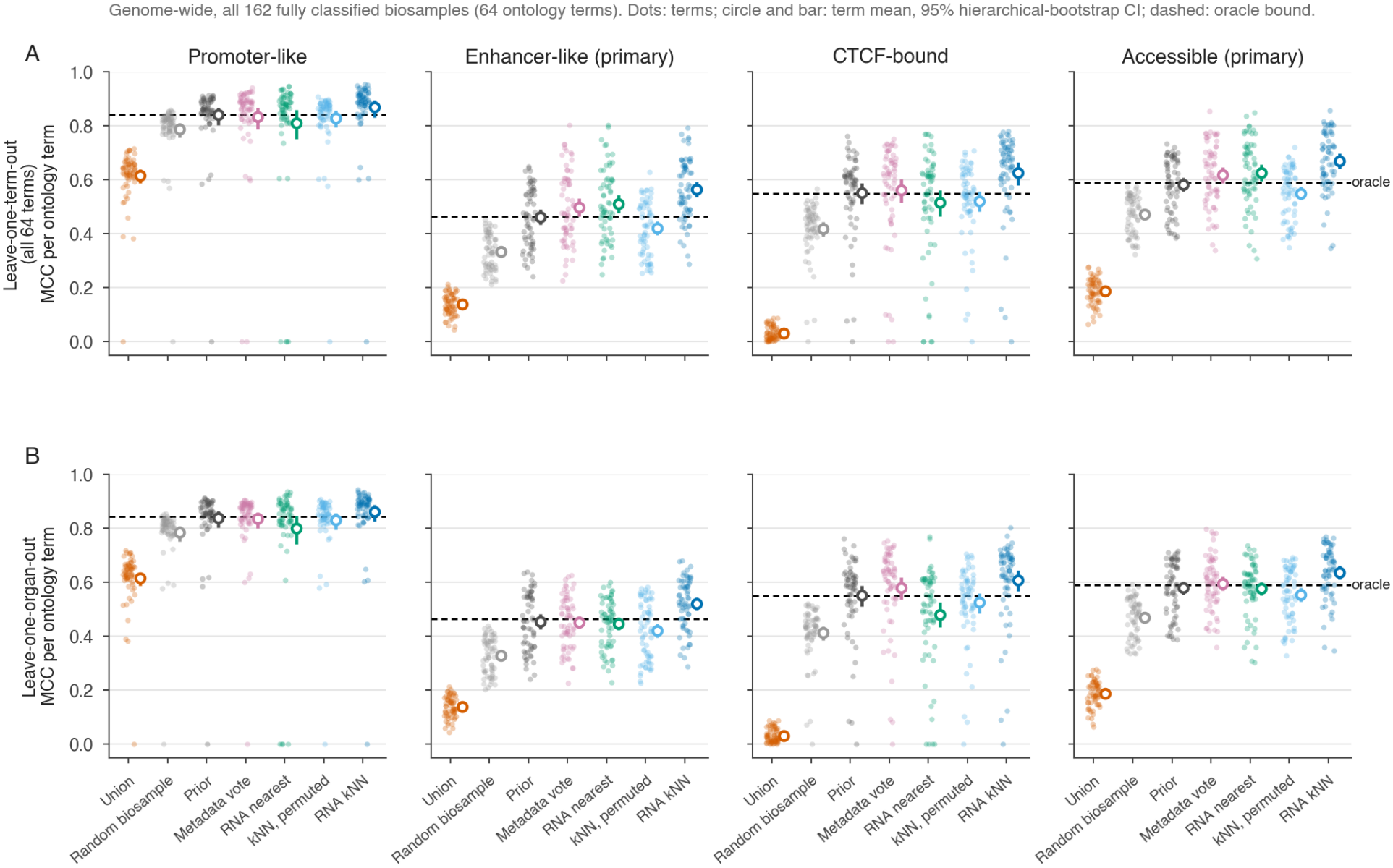
Label-only predictors evaluated genome-wide with biosamples held out. Term-averaged MCC of seven predictors for each channel, with (A) each ontology term held out in turn and (B) each organ group held out in turn. Small dots: ontology terms; open circle and bar: term mean with 95% hierarchical-bootstrap interval; dashed line: cell-agnostic oracle bound. None of these predictors reads DNA sequence.

**Table 1.** Biosample partitions. Fully classified ENCODE v4 annotation sets with a matched transcriptome, split by ontology term. test_far contains all terms annotated to pancreas, thyroid gland or spleen.

| Partition | Annotation sets | Ontology terms | Role |
|---|---|---|---|
| Training | 99 | 36 | Pool for the pre-specified split; hyperparameter tuning |
| Validation | 16 | 6 | Hyperparameter tuning; checkpoint selection (pilot) |
| test_near | 29 | 15 | Held-out cell types |
| test_far | 18 | 7 | Held-out organs (pancreas, thyroid gland, spleen) |
| Total | 162 | 64 | Leave-one-term-out and leave-one-organ-out schemes |

**Table 2.** Term-averaged MCC of label-only predictors, genome-wide. Each value is the mean over ontology terms of the mean MCC over the annotation sets of the term. LOTO: leave-one-term-out (162 sets, 64 terms); LOOO: leave-one-organ-out. ELS and CA are the primary channels. *The oracle uses the evaluated labels to set its threshold and is not a deployable method.

| Predictor | LOTO PLS | LOTO ELS | LOTO CTCF | LOTO CA | LOOO PLS | LOOO ELS | LOOO CTCF | LOOO CA |
|---|---|---|---|---|---|---|---|---|
| Registry union | 0.62 | 0.14 | 0.03 | 0.19 | 0.62 | 0.14 | 0.03 | 0.19 |
| Random biosample | 0.79 | 0.33 | 0.42 | 0.47 | 0.78 | 0.33 | 0.41 | 0.47 |
| Constitutive prior | 0.84 | 0.46 | 0.55 | 0.58 | 0.84 | 0.45 | 0.55 | 0.58 |
| Metadata vote | 0.83 | 0.50 | 0.56 | 0.62 | 0.84 | 0.45 | 0.58 | 0.60 |
| RNA nearest neighbour | 0.81 | 0.51 | 0.52 | 0.63 | 0.80 | 0.45 | 0.48 | 0.58 |
| Permuted kNN (control) | 0.83 | 0.42 | 0.52 | 0.55 | 0.83 | 0.42 | 0.52 | 0.55 |
| **RNA kNN** | **0.87** | **0.56** | **0.63** | **0.67** | **0.86** | **0.52** | **0.61** | **0.64** |
| Cell-agnostic oracle bound* | 0.84 | 0.47 | 0.55 | 0.59 | 0.84 | 0.47 | 0.55 | 0.59 |

### Simple label-only predictors set a high bar

Predictors that use the labels of other biosamples, and no DNA sequence, are much more accurate than the union (Figure 2, Table 2). In the leave-one-term-out (LOTO) scheme, the constitutive prior reaches 0.46 for enhancer-like and 0.58 for accessible elements, close to the cell-agnostic oracle bound (0.47 and 0.59). The labels of a randomly chosen profiled biosample are clearly worse than the prior (0.33 and 0.47): averaging over biosamples matters more than copying any single one.

Two predictors that use information about the held-out biosample are only modestly better than the prior. In LOTO, the metadata vote improves on the prior by +0.04 (95% CI 0.01 to 0.06; p = 0.0052) for ELS, and the single RNA nearest neighbour by +0.05 (95% CI 0.02 to 0.08; p = 0.0028). Neither gain survives when whole organs are held out (LOOO; metadata vote −0.003 (95% CI −0.02 to 0.01; p = 0.6); nearest neighbour −0.01 (95% CI −0.03 to 0.02; p = 0.53)). The nearest neighbour is also no better than the metadata vote (+0.01 (95% CI −0.01 to 0.03; p = 0.28) in LOTO) and is unstable for PLS and CTCF, where it is worse than the prior in several terms (Figure 2). Transferring the labels of one biosample therefore adds little to what biosample annotation already provides.

### Transcriptome-weighted label transfer exceeds the cell-agnostic bound

RNA kNN replaces the single neighbour with a similarity-weighted vote. Tuning within the original training and validation partitions selected *k* = 40 neighbours for ELS and 20 for CA, with similarity weights of temperature τ = 0.10 in all four channels (Supplementary Table 2). Applied unchanged to held-out biosamples, RNA kNN was the most accurate predictor in every channel and scheme (Figure 2, Table 2).

For the primary comparison, RNA kNN improved on the constitutive prior by +0.10 (95% CI 0.08 to 0.13; p < 0.0001) for enhancer-like and +0.09 (95% CI 0.06 to 0.11; p < 0.0001) for accessible elements in LOTO (Holm-adjusted p < 0.0001 for ELS and p < 0.0001 for CA; Figure 3, Table 3). The improvement was smaller but clear when whole organs were held out (+0.07 (95% CI 0.05 to 0.09; p < 0.0001) and +0.06 (95% CI 0.04 to 0.08; p < 0.0001)) and in the three organs reserved in advance (+0.11 (95% CI 0.08 to 0.15; p < 0.0001) and +0.09 (95% CI 0.05 to 0.13; p < 0.0001), 7 terms). It also held for promoter-like (+0.028 (95% CI 0.021 to 0.035; p < 0.0001)) and CTCF-bound elements (+0.07 (95% CI 0.05 to 0.10; p < 0.0001)) in LOTO. The only channel and scheme in which RNA kNN did not clearly improve on the prior was CTCF in the reserved organs (+0.03 (95% CI −0.06 to 0.11; p = 0.5)).

**Figure 3.**
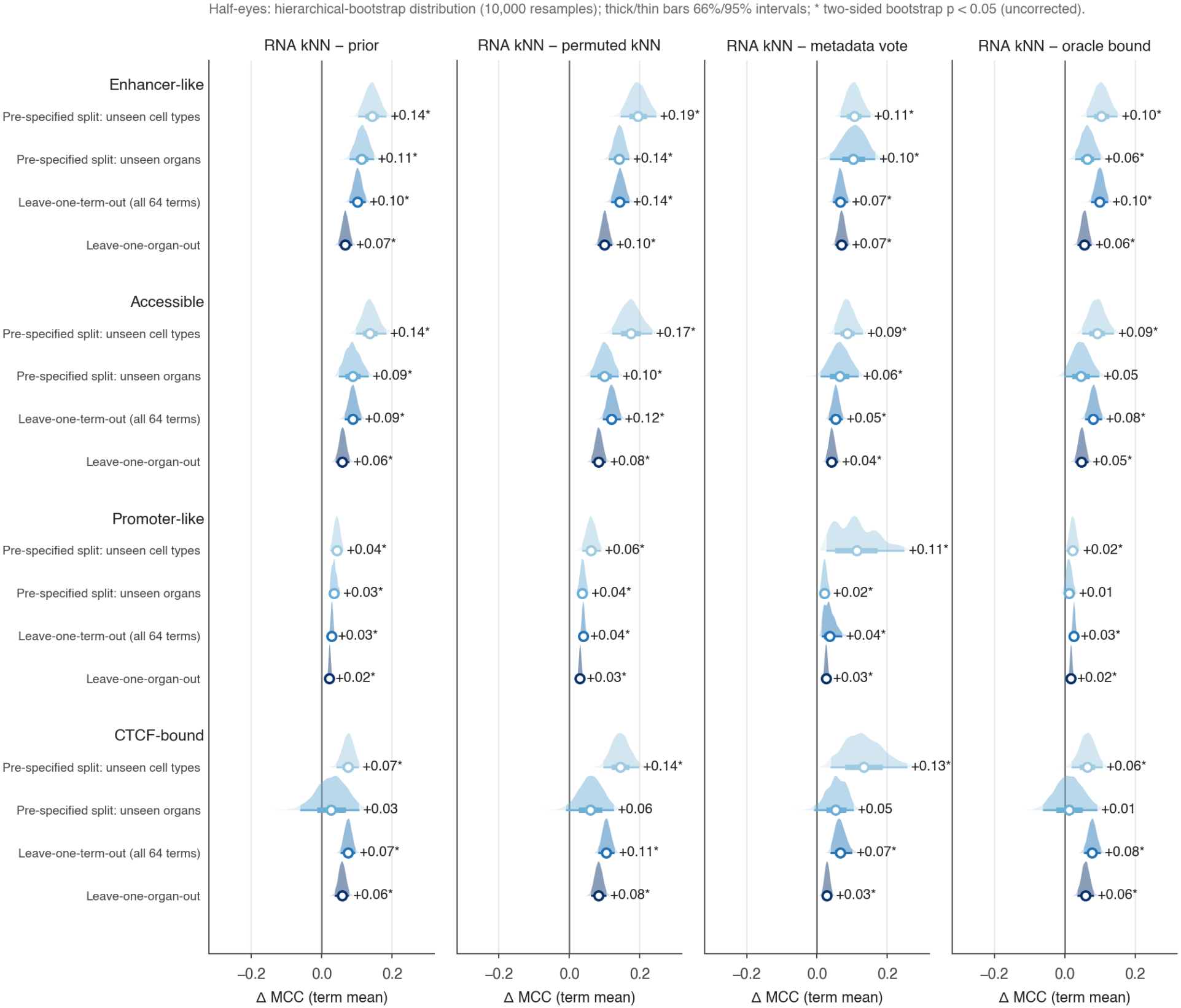
RNA kNN exceeds the constitutive prior, the permuted-similarity control, the metadata vote and the cell-agnostic oracle bound. Half-eye plots show the hierarchical-bootstrap distribution (10,000 resamples) of the term-averaged paired difference in MCC, with 66% (thick) and 95% (thin) intervals, for each channel and each biosample hold-out scheme. Asterisks mark two-sided bootstrap p < 0.05 (uncorrected; see Table 3 for the Holm-adjusted primary comparison).

**Table 3.** Paired differences in term-averaged MCC (Δ) for the primary channels, with 95% hierarchical-bootstrap intervals and two-sided bootstrap p-values. The primary comparison (RNA kNN − prior, leave-one-term-out) is Holm-adjusted across ELS and CA; all other comparisons are uncorrected.

| Scheme | Comparison | ELS | CA |
|---|---|---|---|
| Pre-specified split, test_near (15 terms) | RNA kNN − prior | +0.14 (95% CI 0.10 to 0.18; p < 0.0001) | +0.14 (95% CI 0.10 to 0.18; p < 0.0001) |
| Pre-specified split, test_near (15 terms) | RNA kNN − oracle bound | +0.10 (95% CI 0.06 to 0.15; p < 0.0001) | +0.09 (95% CI 0.05 to 0.14; p < 0.0001) |
| Pre-specified split, test_near (15 terms) | RNA kNN − permuted kNN | +0.19 (95% CI 0.15 to 0.25; p < 0.0001) | +0.17 (95% CI 0.12 to 0.23; p < 0.0001) |
| Pre-specified split, test_near (15 terms) | RNA kNN − metadata vote | +0.11 (95% CI 0.07 to 0.15; p < 0.0001) | +0.09 (95% CI 0.05 to 0.13; p < 0.0001) |
| Pre-specified split, test_near (15 terms) | Nearest neighbour − prior | +0.08 (95% CI 0.000 to 0.14; p = 0.05) | +0.08 (95% CI 0.004 to 0.15; p = 0.039) |
| Pre-specified split, test_far (7 terms) | RNA kNN − prior | +0.11 (95% CI 0.08 to 0.15; p < 0.0001) | +0.09 (95% CI 0.05 to 0.13; p < 0.0001) |
| Pre-specified split, test_far (7 terms) | RNA kNN − oracle bound | +0.06 (95% CI 0.03 to 0.10; p < 0.0001) | +0.05 (95% CI −0.001 to 0.10; p = 0.056) |
| Pre-specified split, test_far (7 terms) | RNA kNN − permuted kNN | +0.14 (95% CI 0.11 to 0.17; p < 0.0001) | +0.10 (95% CI 0.06 to 0.14; p < 0.0001) |
| Pre-specified split, test_far (7 terms) | RNA kNN − metadata vote | +0.10 (95% CI 0.04 to 0.17; p = 0.0026) | +0.06 (95% CI 0.01 to 0.12; p = 0.017) |
| Pre-specified split, test_far (7 terms) | Nearest neighbour − prior | +0.05 (95% CI −0.02 to 0.12; p = 0.17) | +0.05 (95% CI −0.01 to 0.11; p = 0.1) |
| Leave-one-term-out (64 terms) | RNA kNN − prior | +0.10 (95% CI 0.08 to 0.13; p < 0.0001) | +0.09 (95% CI 0.06 to 0.11; p < 0.0001) |
| Leave-one-term-out (64 terms) | RNA kNN − oracle bound | +0.10 (95% CI 0.07 to 0.12; p < 0.0001) | +0.08 (95% CI 0.06 to 0.10; p < 0.0001) |
| Leave-one-term-out (64 terms) | RNA kNN − permuted kNN | +0.14 (95% CI 0.12 to 0.17; p < 0.0001) | +0.12 (95% CI 0.10 to 0.15; p < 0.0001) |
| Leave-one-term-out (64 terms) | RNA kNN − metadata vote | +0.07 (95% CI 0.04 to 0.09; p < 0.0001) | +0.05 (95% CI 0.03 to 0.07; p < 0.0001) |
| Leave-one-term-out (64 terms) | Nearest neighbour − prior | +0.05 (95% CI 0.02 to 0.08; p = 0.0028) | +0.04 (95% CI 0.01 to 0.07; p = 0.007) |
| Leave-one-organ-out (64 terms) | RNA kNN − prior | +0.07 (95% CI 0.05 to 0.09; p < 0.0001) | +0.06 (95% CI 0.04 to 0.08; p < 0.0001) |
| Leave-one-organ-out (64 terms) | RNA kNN − oracle bound | +0.06 (95% CI 0.04 to 0.08; p < 0.0001) | +0.05 (95% CI 0.03 to 0.07; p < 0.0001) |
| Leave-one-organ-out (64 terms) | RNA kNN − permuted kNN | +0.10 (95% CI 0.08 to 0.12; p < 0.0001) | +0.08 (95% CI 0.06 to 0.10; p < 0.0001) |
| Leave-one-organ-out (64 terms) | RNA kNN − metadata vote | +0.07 (95% CI 0.05 to 0.09; p < 0.0001) | +0.04 (95% CI 0.02 to 0.06; p < 0.0001) |
| Leave-one-organ-out (64 terms) | Nearest neighbour − prior | −0.01 (95% CI −0.03 to 0.02; p = 0.53) | −0.002 (95% CI −0.03 to 0.03; p = 0.91) |

Three controls indicate where the gain comes from. First, RNA kNN exceeds the cell-agnostic oracle bound, which uses the evaluated labels to choose its threshold: by +0.10 (95% CI 0.07 to 0.12; p < 0.0001) for ELS and +0.08 (95% CI 0.06 to 0.10; p < 0.0001) for CA in LOTO, and by +0.06 (95% CI 0.04 to 0.08; p < 0.0001) and +0.05 (95% CI 0.03 to 0.07; p < 0.0001) in LOOO. In the three reserved organs the difference was clear for ELS (+0.06 (95% CI 0.03 to 0.10; p < 0.0001)) but not for CA (+0.05 (95% CI −0.001 to 0.10; p = 0.056)).

Because the oracle approximates the best answer that can be shared by all cell states (Materials and methods), RNA kNN must be using information that is specific to the held-out cell state. Second, the same vote with permuted similarities is worse than the prior (0.42 for ELS and 0.55 for CA; −0.04 (95% CI −0.05 to −0.03; p < 0.0001) for ELS), and RNA kNN exceeds it by +0.14 (95% CI 0.12 to 0.17; p < 0.0001) and +0.12 (95% CI 0.10 to 0.15; p < 0.0001). The gain therefore requires the transcriptome similarities and does not arise from averaging many label sets. Third, RNA kNN exceeds the metadata vote for ELS by +0.07 (95% CI 0.04 to 0.09; p < 0.0001) in LOTO and +0.07 (95% CI 0.05 to 0.09; p < 0.0001) in LOOO, so the transcriptome carries information beyond biosample classification and organ.

### The advantage is robust to shared donors, threshold choice and tuning

Holding out every set from the same donor as well as the same term reduced the mean pool from 146 to 131 sets but changed the results little (Supplementary Table 4). In donor-excluded LOTO, RNA kNN improved on the prior by +0.09 (95% CI 0.07 to 0.12; p < 0.0001) for ELS and +0.08 (95% CI 0.05 to 0.10; p < 0.0001) for CA, and exceeded the oracle bound by +0.08 (95% CI 0.05 to 0.10; p < 0.0001) and +0.06 (95% CI 0.04 to 0.09; p < 0.0001). Shared donors therefore explain at most a small part of the gain. The comparison does not depend on the MCC threshold either: the average precision of the continuous kNN score exceeded that of the prior frequency by +0.12 (95% CI 0.09 to 0.14; p < 0.0001) for ELS and +0.08 (95% CI 0.06 to 0.10; p < 0.0001) for CA in LOTO (+0.11 and +0.07 with donor exclusion), whereas permuted kNN had a lower AP than the prior (0.43 versus 0.49 for ELS).

The gain needs a broad, weighted vote. With τ = 0.1, the AP gain over the prior for ELS rose from +0.03 (p = 0.055) with *k* = 5 to +0.11 with *k* = 20 and +0.12 with *k* = 80, with the same pattern for CA. Uniform weights over 40 neighbours gave about half the gain (+0.06 for ELS and +0.04 for CA). Thus the result is not sensitive to the exact choice of *k* above about 20, but the transcriptome similarity matters both for choosing the neighbours and for weighting them. Finally, on the 47 sets that were never used for tuning, RNA kNN improved on the prior by +0.11 (95% CI 0.08 to 0.14; p < 0.0001) for ELS and +0.10 (95% CI 0.06 to 0.13; p < 0.0001) for CA in LOTO, so the reuse of tuning sets in LOTO does not explain the advantage.

### Results replicate on the test chromosomes and on homology-purged windows

The genome-wide analysis above reuses the training chromosomes, which is legitimate for predictors that read no sequence. For direct comparability with sequence models, we repeated the original pre-specified comparison of RNA nearest-neighbour transfer with the prior on chromosomes 20–22 and on 8,000 homology-purged test windows (Supplementary Figure 2). For enhancer-like elements in the test_near partition, transfer improved on the prior by +0.099 (95% CI 0.022 to 0.168; p = 0.013) on chromosomes 20–22 and by +0.149 (95% CI 0.075 to 0.221; p = 0.0002) on purged windows. In the test_far partition the corresponding differences were +0.064 (95% CI −0.004 to 0.135; p = 0.063) and +0.090 (95% CI 0.030 to 0.141; p = 0.0044). Transfer never exceeded the oracle bound in these analyses, consistent with the genome-wide results for the single neighbour.

### Use case: a transcriptome-conditioned segmentation model at reduced compute

Finally, we used the benchmark to evaluate CondSeg, a segmentation model whose regulatory decoder is conditioned on the transcriptome of the biosample (Figure 4, Supplementary Figure 1). On purged test windows of test_near biosamples, CondSeg improved on an identical prompt-free model trained on the union task by +0.043 (95% CI 0.020 to 0.069; p < 0.0001) in accessible-element MCC. A model trained with prompts shuffled across biosamples, which can learn the conditional training regime but not the relationship between transcriptome and chromatin, was as accurate: the difference between CondSeg and this model was −0.010 (95% CI −0.020 to 0.001; p = 0.079) for test_near and +0.001 (95% CI −0.016 to 0.019; p = 0.95) for test_far biosamples (three seeds each). Threshold-free metrics agreed. CondSeg improved on the prompt-free model in accessible-element auPRC by +0.054 (95% CI 0.044 to 0.064; p < 0.0001), but was slightly worse than the shuffled-prompt model (−0.001 (95% CI −0.002 to −0.0004; p = 0.0074)). For enhancer-like elements, auPRC was low for all models (CondSeg 0.060); CondSeg exceeded the prompt-free model by +0.022 (95% CI 0.015 to 0.029; p < 0.0001) but the shuffled-prompt model by only +0.001 (95% CI 0.0001 to 0.001; p = 0.011). All sequence models remained far below the label-only predictors evaluated on the same windows (CA MCC: CondSeg 0.22, prior 0.50, RNA nearest neighbour 0.60). These models were trained at reduced compute and are not evidence that conditioning cannot work. They show, however, that without a shuffled-prompt control the improvement over a prompt-free model would have been attributed to the transcriptome.

**Figure 4.**
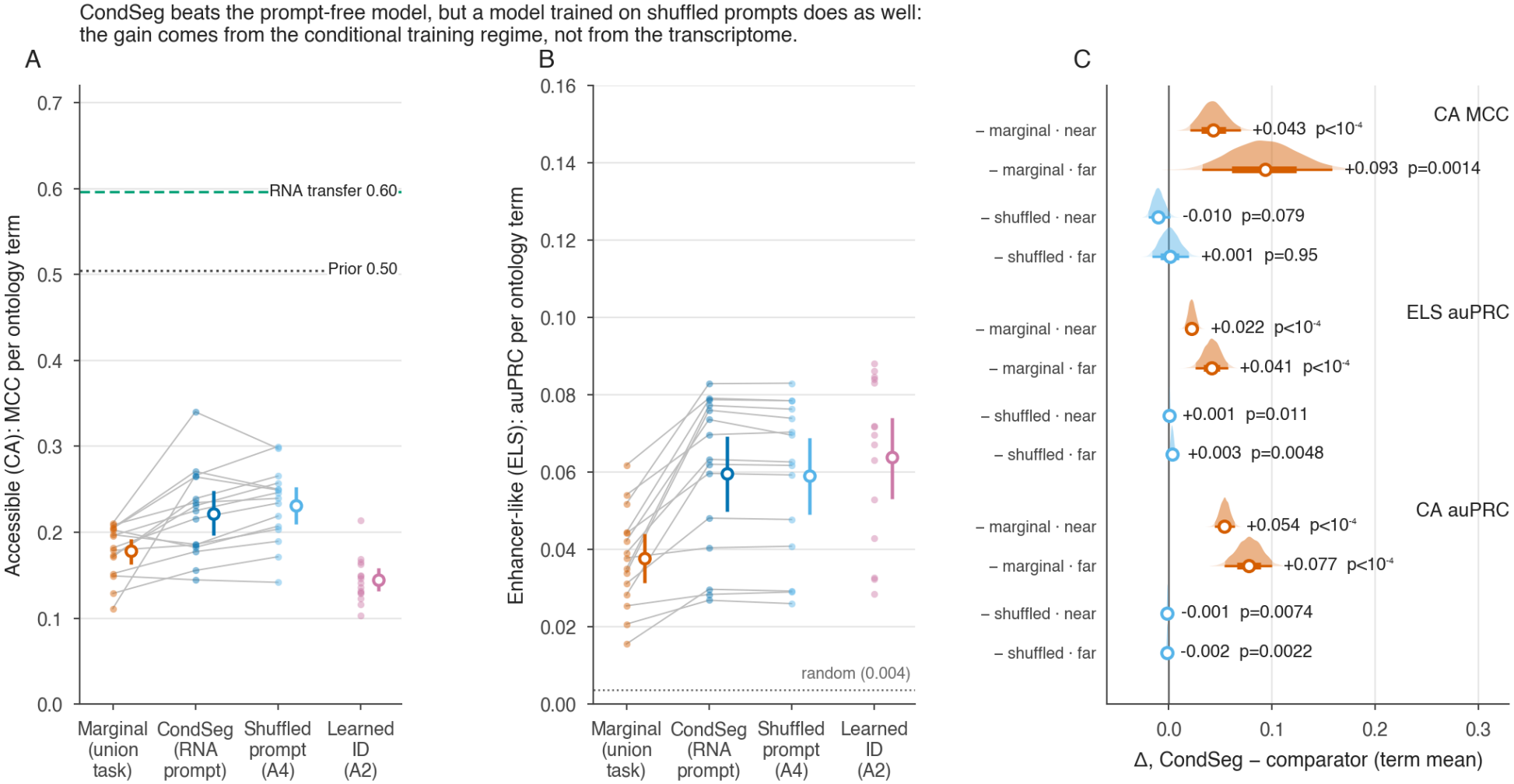
A shuffled-prompt control accounts for the apparent benefit of transcriptome conditioning in a reduced-compute pilot. (A) Accessible-element MCC and (B) enhancer-like auPRC on 8,000 homology-purged test windows for test_near biosamples, for the prompt-free model (Marginal), CondSeg, the shuffled-prompt model (A4) and a learned-identity model (A2); grey lines connect ontology terms, open circles and bars show term means with 95% intervals, averaged over seeds. Horizontal lines in (A) give the label-only prior and RNA nearest neighbour on the same windows. (C) Paired differences between CondSeg and the prompt-free or shuffled-prompt model, for test_near and test_far biosamples.

## Discussion

We set out to measure what a cell-agnostic label definition costs regulatory segmentation and what a cell-aware method must beat. Three results stand out. First, the registry union describes any single biosample poorly, so the accuracy of union-trained annotators on the union task says little about their accuracy in a given cell type. Second, label-only predictors that never read DNA are strong, and a cell-agnostic oracle bound is already close to the constitutive prior. Third, a simple similarity-weighted vote over transcriptionally similar profiled biosamples exceeds this bound in all four channels when ontology terms or organs are held out, and loses its advantage when similarities are permuted.

The comparison between RNA kNN and the single nearest neighbour is instructive. Both use the same transcriptome similarities, but copying one biosample inherits all of its idiosyncrasies, including technical ones, and was no better than biosample metadata. Weighting several neighbours by similarity keeps the cell-state signal while averaging out these idiosyncrasies. With the selected temperature (τ = 0.10), closer neighbours receive more weight than distant ones, but all 40 neighbours contribute. RNA kNN is closely related to similarity-weighted imputation of epigenomic tracks (Ernst & Kellis, 2015), and our prior corresponds to the average-activity baseline that has repeatedly proved hard to beat in cross-cell-type prediction (Schreiber et al., 2020a; Schreiber et al., 2023). We do not present it as a new method; its value here is as a reference that is simple, uses only a transcriptome of the target, and sets a bar above the cell-agnostic bound. Related work has also shown that gene expression helps predict chromatin accessibility in unseen cell types when combined with sequence (Nair et al., 2019; Gao et al., 2024). Our results suggest that, on the reference genome, much of this benefit may be available without reading sequence at all, and that sequence-and-expression models should be compared with RNA kNN.

These findings have practical consequences for evaluating cell-aware regulatory annotators. We recommend that such models report (i) the union ceiling, so that readers can see how much of the task is cell-specific; (ii) RNA kNN and the cell-agnostic oracle bound computed on the same elements and biosamples; (iii) a shuffled-prompt or permuted-similarity control, because a conditional training regime can improve accuracy without using the conditioning information, as in our pilot; and (iv) inference at the level of ontology terms rather than annotation sets, with biosamples held out by term or organ. Sequence models retain a role that label-only predictors cannot fill: predicting the regulatory activity of sequences that have never been assayed, such as variants, other individuals and synthetic constructs. The benchmark defines the bar they must clear on the reference genome before such extrapolations can be trusted.

Our study has several limitations. The labels are themselves derived from four assays (DNase-seq, H3K4me3, H3K27ac and CTCF ChIP-seq) through the registry’s classification rules, so the benchmark measures agreement with ENCODE’s definitions rather than with function. The panel of 162 fully classified biosamples with a transcriptome is dominated by tissues and a few cell lines, and the pre-specified test_far partition contains only 7 terms, which limits precision; the LOTO and LOOO schemes address this, but the kNN hyperparameters were tuned on biosamples that LOTO and LOOO later hold out, which could favour RNA kNN in those schemes; the pre-specified split is free of this effect, and LOTO restricted to sets never used for tuning gave the same result. Similarly, donor exclusion reduced but did not remove the advantage, although it cannot exclude batch effects shared across donors. RNA kNN requires a transcriptome of the target cell state and a panel of profiled biosamples with similar transcriptomes, and its accuracy will fall for cell states far from the panel. MCC was computed over nucleotides with all non-registry bases counted as true negatives, which makes values comparable across biosamples but not directly comparable to element-level metrics. Finally, the CondSeg pilot was trained at a fraction of the planned compute on a laptop, with few seeds, and should be read as an illustration of the evaluation protocol rather than as a test of transcriptome conditioning.

In conclusion, cell state is the dominant source of error for regulatory segmentation measured against biosample-resolved labels, and a transparent label-only baseline that uses the transcriptome already exceeds the cell-agnostic oracle bound. We hope that the released benchmark and baselines make it easier to tell when a cell-aware sequence model has learned something that a lookup cannot provide.

## Supporting information

Supplementary Table 3: per-set MCC of every predictor in every scheme

## Supplementary information

**Supplementary Figure 1 -** Training and validation curves of the pilot models.

**Supplementary Figure 2 -** Replication of the pre-specified comparison on chromosomes 20–22 and on 8,000 homology-purged 3-kb test windows. (A) Term-averaged MCC of the union, constitutive prior and RNA nearest neighbour for test_near and test_far biosamples. (B) Paired differences between RNA nearest neighbour and the prior or the oracle bound.

**Supplementary Table 1 -** The 162 annotation sets analysed, with ontology term, biosample classification, organ annotations, partition and leave-one-organ-out group.

**Supplementary Table 2 -** Tuned hyperparameters of RNA kNN and the metadata vote for each channel, with inner leave-one-term-out MCC.

**Supplementary Table 3 -** Per-set MCC of every predictor in every scheme (machine-readable).

**Supplementary Table 4 -** Robustness of the RNA kNN advantage. Term-averaged MCC and bp-weighted average precision (AP) of RNA kNN, the prior, permuted kNN and the oracle bound in LOTO, donor-excluded LOTO and LOTO restricted to sets never used for tuning, with hierarchical-bootstrap differences (95% percentile intervals, two-sided p). LOTO: 162 sets, 64 terms, mean pool 146 sets. LOTO-donor: as LOTO, but the pool also excludes sets sharing a donor with the held-out sets (mean pool 131). LOTO-untuned: LOTO results for the 47 sets (22 terms) of the test_near and test_far partitions, which were never used for tuning. AP is shown for ELS and CA only, because one set has no PLS or CTCF elements; the oracle has no continuous score.

**Supplementary Note 1 -** Incorrect Conv1d input gradients on the PyTorch MPS backend.

## Acknowledgements

We thank the ENCODE Consortium and the SCREEN team for releasing biosample-resolved cCRE annotations and transcriptome data, and the authors of SegmentNT for publishing detailed error analyses.

*Use of AI tools.* The author used Claude Opus 5.5 (Anthropic) for grammar and typography editing of the manuscript, and as an assistant for writing analysis code and drafting text. The author designed the study, directed, ran and checked all analyses, reviewed and revised all code and text, and takes full responsibility for the data, analyses, text and conclusions. Every number in the manuscript is generated by deposited scripts from deposited result files. No figure was generated by an AI image model.

## Data, scripts, code, and supplementary information availability

All input data are public: GENCODE v44; the ENCODE SCREEN v4 registry (GRCh38-cCREs.v4.bed); ENCODE v4 biosample-resolved cCRE annotation sets and RNA-seq gene quantifications (accessions in Supplementary Table 1); Ensembl paralogs (release 116 archive); UCSC hg38. Processed labels (bit-packed label matrix), biosample splits, transcriptome profiles, per-set results of every predictor and the source data of every figure are available at https://doi.org/10.5281/zenodo.24843943 (Pandey, 2026a). Scripts and code (benchmark construction, label-only predictors, cross-validation, pilot model, statistics, figures and manuscript rendering) are available at https://doi.org/10.5281/zenodo.24844265 (Pandey, 2026b). Supplementary information (Supplementary Figures 1–2, Supplementary Tables 1–4, Supplementary Note 1) is available with the preprint and in the data record (Pandey, 2026a).

