## Supplementary Information: Supplementary Figures S1-S2, Supplementary Tables S1, S2 and S4, and Supplementary Note 1 for "How much does cell state matter for regulatory genome segmentation? A leak-free benchmark with transcriptome-weighted label baselines"

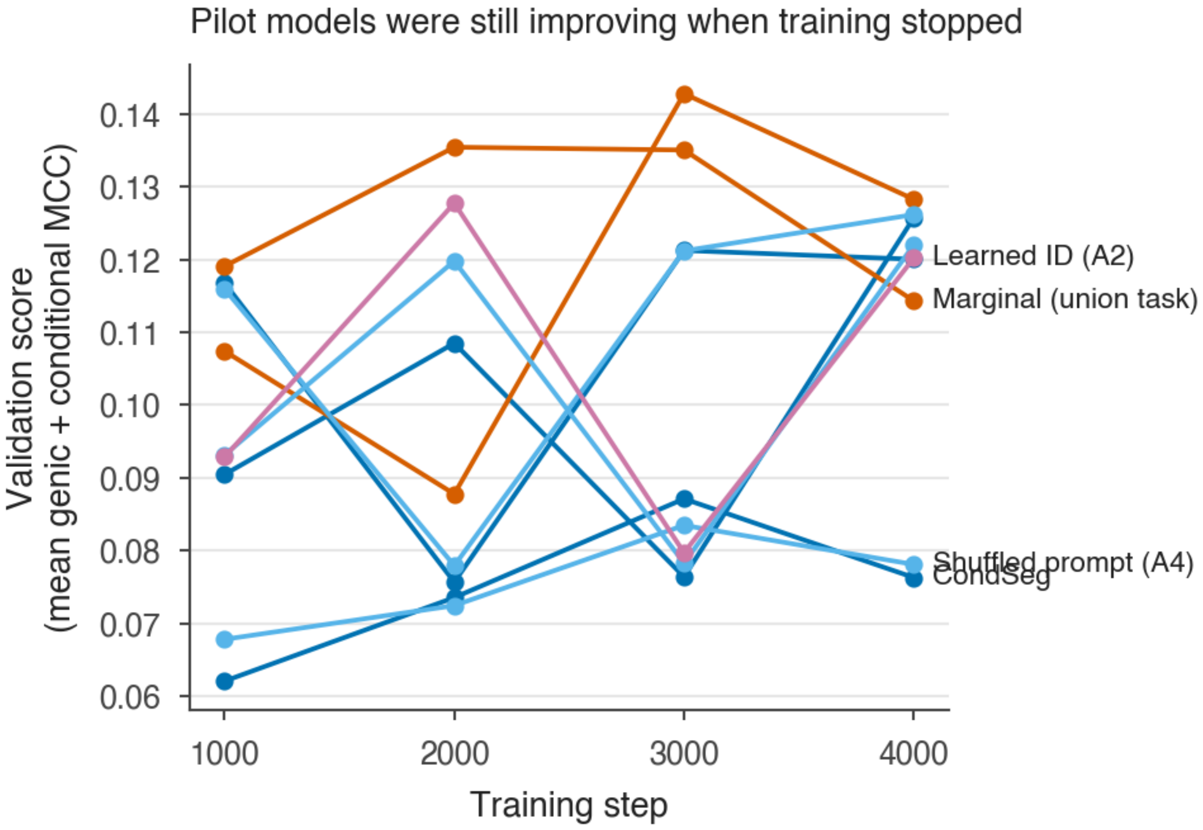



**Supplementary Figure 1 -** Training and validation curves of the pilot models.

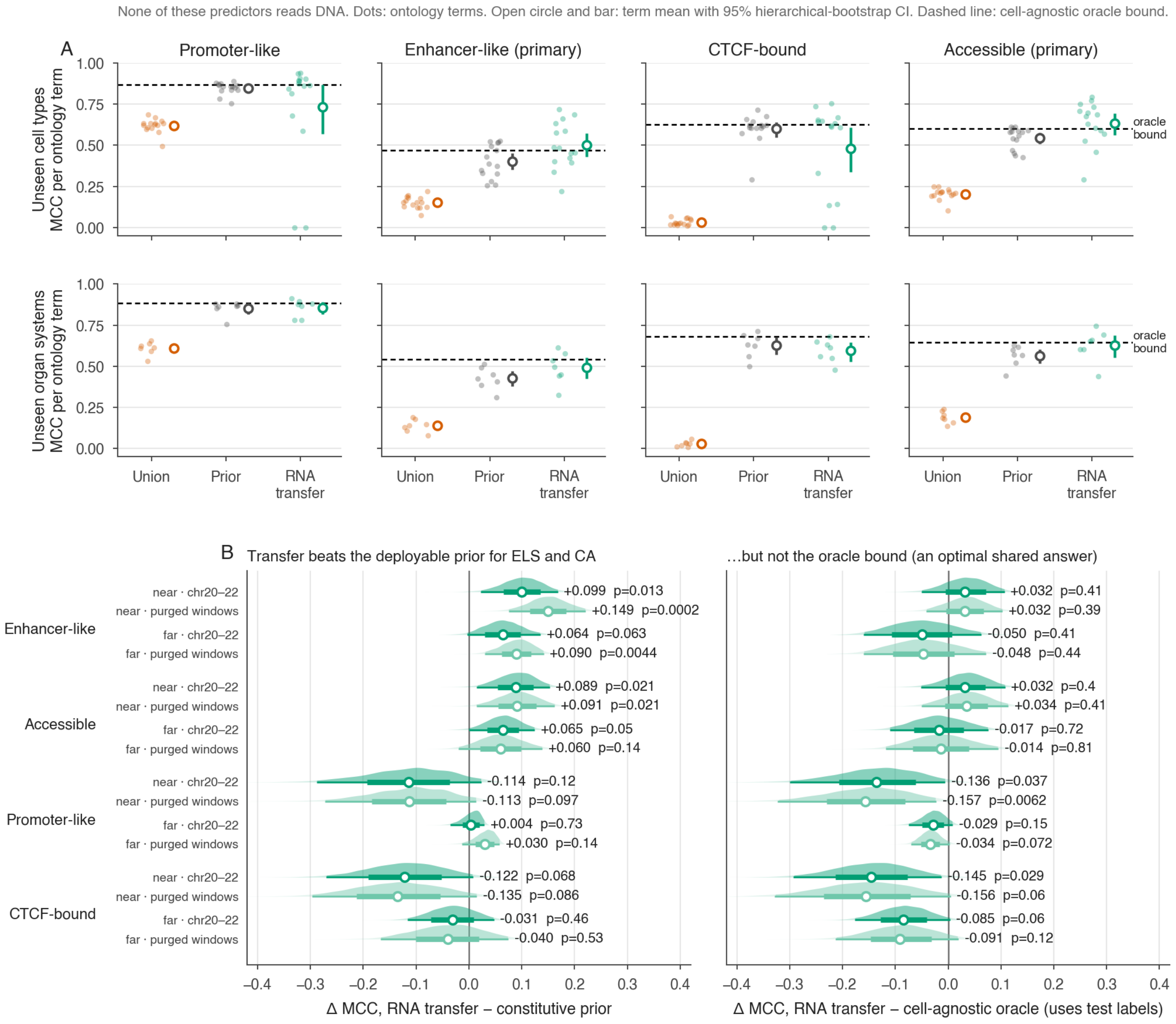


**Supplementary Figure 2 -** Replication of the pre-specified comparison on chromosomes 20–22 and on 8,000 homology-purged 3-kb test windows. (A) Term-averaged MCC of the union, constitutive prior and RNA nearest neighbour for test_near and test_far biosamples. (B) Paired differences between RNA nearest neighbour and the prior or the oracle bound.

### Supplementary tables

**Supplementary Table 1 -** The 162 annotation sets analysed, with ontology term, biosample classification, organ annotations, partition and leave-one-organ-out group.

| annotation set | term name | classification | organs | partition | looo group |
| --- | --- | --- | --- | --- | --- |
| ENCSR832ZML | A673 | cell line | musculature of body | train/val | musculature of body |
| ENCSR995QGV | AG04450 | cell line | connective tissue, lung | test near | connective tissue |
| ENCSR972DQO | CD14-positive monocyte | primary cell | blood, bodily fluid | train/val | blood |

| annotation set | term name | classification | organs | partition | looo group |
| --- | --- | --- | --- | --- | --- |
| ENCSR901DUR | Caco-2 | cell line | colon, intestine, large intestine | train/val | colon |
| ENCSR398LKB | GM12878 | cell line | blood, bodily fluid | train/val | blood |
| ENCSR312UCR | GM23338 | cell line | skin of body | train/val | skin of body |
| ENCSR435NFO | GM23338 | cell line | skin of body | train/val | skin of body |
| ENCSR860EVA | H1 | cell line | embryo | train/val | embryo |
| ENCSR353MML | H9 | cell line | embryo | train/val | embryo |
| ENCSR647UAG | HCT116 | cell line | colon, epithelium, intestine, large intestine | train/val | colon |
| ENCSR016PWE | HFFc6 | cell line | connective tissue, penis | train/val | connective tissue |
| ENCSR642OII | HeLa-S3 | cell line | epithelium, uterus | train/val | epithelium |
| ENCSR399UGX | HepG2 | cell line | endocrine gland, epithelium, exocrine gland, liver | train/val | endocrine gland |
| ENCSR820CSU | IMR-90 | cell line | connective tissue, lung | train/val | connective tissue |
| ENCSR913HQX | K562 | cell line | blood, bodily fluid | train/val | blood |
| ENCSR891IDS | MCF-7 | cell line | epithelium, exocrine gland, mammary gland | train/val | epithelium |
| ENCSR292RCB | OCI-LY7 | cell line | blood, bodily fluid | test near | blood |
| ENCSR912HXU | PC-3 | cell line | prostate gland | train/val | prostate gland |
| ENCSR757TAV | PC-9 | cell line | lung | test near | lung |
| ENCSR308YDK | Panc1 | cell line | epithelium, pancreas | test far | epithelium |
| ENCSR131MNT | Peyer’s patch | tissue | intestine, lymphoid tissue | test near | intestine |
| ENCSR275MGO | Peyer’s patch | tissue | intestine, lymphoid tissue | test near | intestine |
| ENCSR546QDM | Peyer’s patch | tissue | intestine, lymphoid tissue | test near | intestine |
| ENCSR652GHH | Peyer’s patch | tissue | intestine, lymphoid tissue | test near | intestine |
| ENCSR158XCU | SK-N-SH | cell line | brain | train/val | brain |
| ENCSR308UFV | adrenal gland | tissue | adrenal gland, endocrine gland | train/val | adrenal gland |
| ENCSR335GWQ | adrenal gland | tissue | adrenal gland, endocrine gland | train/val | adrenal gland |
| ENCSR342VQW | adrenal gland | tissue | adrenal gland, endocrine gland | train/val | adrenal gland |
| ENCSR374VNP | adrenal gland | tissue | adrenal gland, endocrine gland | train/val | adrenal gland |
| ENCSR518WBT | adrenal gland | tissue | adrenal gland, endocrine gland | train/val | adrenal gland |

| annotation set | term name | classification | organs | partition | looo group |
| --- | --- | --- | --- | --- | --- |
| ENCSR212NYL | ascending aorta | tissue | arterial blood vessel, blood vessel, vasculature | test near | arterial blood vessel |
| ENCSR675PLP | ascending aorta | tissue | arterial blood vessel, blood vessel, vasculature | test near | arterial blood vessel |
| ENCSR021PEA | astrocyte | primary cell | brain, spinal cord | train/val | brain |
| ENCSR324SWY | astrocyte | in vitro differentiated cells | brain, spinal cord | train/val | brain |
| ENCSR238SRL | body of pancreas | tissue | pancreas | test far | pancreas |
| ENCSR440WHZ | body of pancreas | tissue | pancreas | test far | pancreas |
| ENCSR443UWW | body of pancreas | tissue | pancreas | test far | pancreas |
| ENCSR845JOV | breast epithelium | tissue | breast, epithelium | test near | breast |
| ENCSR890QVX | cardiac muscle cell | in vitro differentiated cells | heart, musculature of body | train/val | heart |
| ENCSR549LPD | chondrocyte | in vitro differentiated cells | connective tissue | train/val | connective tissue |
| ENCSR515SMI | colonic mucosa | tissue | colon, intestine, large intestine | train/val | colon |
| ENCSR001JEM | dorsolateral prefrontal cortex | tissue | brain | train/val | brain |
| ENCSR017DPN | dorsolateral prefrontal cortex | tissue | brain | train/val | brain |
| ENCSR053ATG | dorsolateral prefrontal cortex | tissue | brain | train/val | brain |
| ENCSR056UXO | dorsolateral prefrontal cortex | tissue | brain | train/val | brain |
| ENCSR058QHN | dorsolateral prefrontal cortex | tissue | brain | train/val | brain |
| ENCSR061PWC | dorsolateral prefrontal cortex | tissue | brain | train/val | brain |
| ENCSR066RCB | dorsolateral prefrontal cortex | tissue | brain | train/val | brain |
| ENCSR095RUP | dorsolateral prefrontal cortex | tissue | brain | train/val | brain |
| ENCSR130LHJ | dorsolateral prefrontal cortex | tissue | brain | train/val | brain |
| ENCSR198RHO | dorsolateral prefrontal cortex | tissue | brain | train/val | brain |
| ENCSR206GVQ | dorsolateral prefrontal cortex | tissue | brain | train/val | brain |
| ENCSR220UUH | dorsolateral prefrontal cortex | tissue | brain | train/val | brain |
| ENCSR222LCW | dorsolateral prefrontal cortex | tissue | brain | train/val | brain |

| annotation set | term name | classification | organs | partition | looo group |
| --- | --- | --- | --- | --- | --- |
| ENCSR231MJG | dorsolateral prefrontal cortex | tissue | brain | train/val | brain |
| ENCSR264YIR | dorsolateral prefrontal cortex | tissue | brain | train/val | brain |
| ENCSR276NQN | dorsolateral prefrontal cortex | tissue | brain | train/val | brain |
| ENCSR342AJH | dorsolateral prefrontal cortex | tissue | brain | train/val | brain |
| ENCSR388RZI | dorsolateral prefrontal cortex | tissue | brain | train/val | brain |
| ENCSR450HCM | dorsolateral prefrontal cortex | tissue | brain | train/val | brain |
| ENCSR474KCK | dorsolateral prefrontal cortex | tissue | brain | train/val | brain |
| ENCSR482JBD | dorsolateral prefrontal cortex | tissue | brain | train/val | brain |
| ENCSR483SKQ | dorsolateral prefrontal cortex | tissue | brain | train/val | brain |
| ENCSR495HAO | dorsolateral prefrontal cortex | tissue | brain | train/val | brain |
| ENCSR578JTO | dorsolateral prefrontal cortex | tissue | brain | train/val | brain |
| ENCSR580QNU | dorsolateral prefrontal cortex | tissue | brain | train/val | brain |
| ENCSR642SHN | dorsolateral prefrontal cortex | tissue | brain | train/val | brain |
| ENCSR651CRH | dorsolateral prefrontal cortex | tissue | brain | train/val | brain |
| ENCSR719DXQ | dorsolateral prefrontal cortex | tissue | brain | train/val | brain |
| ENCSR740FLB | dorsolateral prefrontal cortex | tissue | brain | train/val | brain |
| ENCSR745OUR | dorsolateral prefrontal cortex | tissue | brain | train/val | brain |
| ENCSR747FLJ | dorsolateral prefrontal cortex | tissue | brain | train/val | brain |
| ENCSR761TKT | dorsolateral prefrontal cortex | tissue | brain | train/val | brain |
| ENCSR794MOA | dorsolateral prefrontal cortex | tissue | brain | train/val | brain |
| ENCSR806VJJ | dorsolateral prefrontal cortex | tissue | brain | train/val | brain |
| ENCSR806YCG | dorsolateral prefrontal cortex | tissue | brain | train/val | brain |
| ENCSR810JSI | dorsolateral prefrontal cortex | tissue | brain | train/val | brain |

| annotation set | term name | classification | organs | partition | looo group |
| --- | --- | --- | --- | --- | --- |
| ENCSR811XCG | dorsolateral prefrontal cortex | tissue | brain | train/val | brain |
| ENCSR826JNM | dorsolateral prefrontal cortex | tissue | brain | train/val | brain |
| ENCSR831NHU | dorsolateral prefrontal cortex | tissue | brain | train/val | brain |
| ENCSR856ZGZ | dorsolateral prefrontal cortex | tissue | brain | train/val | brain |
| ENCSR872CWY | dorsolateral prefrontal cortex | tissue | brain | train/val | brain |
| ENCSR882ABZ | dorsolateral prefrontal cortex | tissue | brain | train/val | brain |
| ENCSR887ADI | dorsolateral prefrontal cortex | tissue | brain | train/val | brain |
| ENCSR903HQB | dorsolateral prefrontal cortex | tissue | brain | train/val | brain |
| ENCSR911EFT | dorsolateral prefrontal cortex | tissue | brain | train/val | brain |
| ENCSR915OFS | dorsolateral prefrontal cortex | tissue | brain | train/val | brain |
| ENCSR932MSF | dorsolateral prefrontal cortex | tissue | brain | train/val | brain |
| ENCSR935ACS | dorsolateral prefrontal cortex | tissue | brain | train/val | brain |
| ENCSR026GRG | endodermal cell | in vitro differentiated cells | embryo | test near | embryo |
| ENCSR221DOT | endothelial cell | in vitro differentiated cells | epithelium | test near | epithelium |
| ENCSR053LQA | esophagus muscularis mucosa | tissue | esophagus, musculature of body | test near | esophagus |
| ENCSR881QBC | esophagus squamous epithelium | tissue | epithelium, esophagus | train/val | epithelium |
| ENCSR326MDE | gastrocnemius medialis | tissue | limb, musculature of body | test near | limb |
| ENCSR494VKA | gastrocnemius medialis | tissue | limb, musculature of body | test near | limb |
| ENCSR552OFK | gastrocnemius medialis | tissue | limb, musculature of body | test near | limb |
| ENCSR840ZJC | gastrocnemius medialis | tissue | limb, musculature of body | test near | limb |
| ENCSR356XIV | glutamatergic neuron | in vitro differentiated cells | | test near | term:CL:0000679 |
| ENCSR005ZCW | heart left ventricle | tissue | heart | test near | heart |
| ENCSR159LOQ | heart left ventricle | tissue | heart | test near | heart |
| ENCSR207NEK | heart left ventricle | tissue | heart | test near | heart |
| ENCSR464LAL | heart left ventricle | tissue | heart | test near | heart |

| annotation set | term name | classification | organs | partition | looo group |
| --- | --- | --- | --- | --- | --- |
| ENCSR688FYF | heart left ventricle | tissue | heart | test near | heart |
| ENCSR171OHX | heart right ventricle | tissue | heart | train/val | heart |
| ENCSR232VHR | heart right ventricle | tissue | heart | train/val | heart |
| ENCSR467GTB | heart right ventricle | tissue | heart | train/val | heart |
| ENCSR627CDN | heart right ventricle | tissue | heart | train/val | heart |
| ENCSR670PZI | heart right ventricle | tissue | heart | train/val | heart |
| ENCSR787DIG | heart right ventricle | tissue | heart | train/val | heart |
| ENCSR791JHD | heart right ventricle | tissue | heart | train/val | heart |
| ENCSR108MZW | hepatocyte | in vitro differentiated cells | endocrine gland, epithelium, exocrine gland, liver | train/val | endocrine gland |
| ENCSR173MJK | keratinocyte | primary cell | epithelium, skin of body | train/val | epithelium |
| ENCSR544NKF | left lung | tissue | lung | train/val | lung |
| ENCSR788DWZ | left lung | tissue | lung | train/val | lung |
| ENCSR399CFF | left ventricle myocardium inferior | tissue | heart | train/val | heart |
| ENCSR415SRO | lower lobe of left lung | tissue | lung | train/val | lung |
| ENCSR801VIX | lower lobe of left lung | tissue | lung | train/val | lung |
| ENCSR404FQU | mesothelial cell of epicardium | in vitro differentiated cells | epithelium, heart, pericardium | train/val | epithelium |
| ENCSR681IUZ | neural crest cell | in vitro differentiated cells | embryo | train/val | embryo |
| ENCSR282EFJ | neural progenitor cell | in vitro differentiated cells | | test near | term:CL:0011020 |
| ENCSR520HPY | osteocyte | in vitro differentiated cells | bone element, connective tissue | train/val | bone element |
| ENCSR486WWG | pancreas | tissue | pancreas | test far | pancreas |
| ENCSR642FFJ | pancreas | tissue | pancreas | test far | pancreas |
| ENCSR697VYB | pancreas | tissue | pancreas | test far | pancreas |
| ENCSR926QQM | pancreas | tissue | pancreas | test far | pancreas |
| ENCSR084YIL | progenitor cell of endocrine pancreas | in vitro differentiated cells | endocrine gland, pancreas | test far | endocrine gland |
| ENCSR045GTX | prostate gland | tissue | prostate gland | train/val | prostate gland |
| ENCSR851XWB | right atrium auricular region | tissue | heart | train/val | heart |
| ENCSR979STW | right atrium auricular region | tissue | heart | train/val | heart |
| ENCSR311SUG | right lobe of liver | tissue | endocrine gland, exocrine gland, liver | train/val | endocrine gland |
| ENCSR395MSR | sigmoid colon | tissue | colon, intestine, large intestine | train/val | colon |
| ENCSR531JDC | sigmoid colon | tissue | colon, intestine, large intestine | train/val | colon |

| annotation set | term name | classification | organs | partition | looo group |
| --- | --- | --- | --- | --- | --- |
| ENCSR094IMO | spleen | tissue | immune organ, spleen | test far | immune organ |
| ENCSR412CRZ | spleen | tissue | immune organ, spleen | test far | immune organ |
| ENCSR415BQU | spleen | tissue | immune organ, spleen | test far | immune organ |
| ENCSR605UXD | spleen | tissue | immune organ, spleen | test far | immune organ |
| ENCSR546CTY | stomach | tissue | stomach | train/val | stomach |
| ENCSR711HPQ | stomach | tissue | stomach | train/val | stomach |
| ENCSR714XBM | stomach | tissue | stomach | train/val | stomach |
| ENCSR932VBC | stomach | tissue | stomach | train/val | stomach |
| ENCSR277NVF | testis | tissue | gonad, testis | train/val | gonad |
| ENCSR575KTI | testis | tissue | gonad, testis | train/val | gonad |
| ENCSR644BTR | thoracic aorta | tissue | arterial blood vessel, blood vessel, vasculature | train/val | arterial blood vessel |
| ENCSR082KAN | thyroid gland | tissue | endocrine gland, thyroid gland | test far | endocrine gland |
| ENCSR251JTX | thyroid gland | tissue | endocrine gland, thyroid gland | test far | endocrine gland |
| ENCSR596EZO | thyroid gland | tissue | endocrine gland, thyroid gland | test far | endocrine gland |
| ENCSR599DTK | thyroid gland | tissue | endocrine gland, thyroid gland | test far | endocrine gland |
| ENCSR083DVJ | tibial nerve | tissue | limb, nerve | train/val | limb |
| ENCSR199PLI | tibial nerve | tissue | limb, nerve | train/val | limb |
| ENCSR420JSS | tibial nerve | tissue | limb, nerve | train/val | limb |
| ENCSR290VEY | transverse colon | tissue | colon, intestine, large intestine | train/val | colon |
| ENCSR420KRJ | transverse colon | tissue | colon, intestine, large intestine | train/val | colon |
| ENCSR508YTF | transverse colon | tissue | colon, intestine, large intestine | train/val | colon |
| ENCSR703QBQ | transverse colon | tissue | colon, intestine, large intestine | train/val | colon |
| ENCSR771DXK | type B pancreatic cell | in vitro differentiated cells | endocrine gland, epithelium, pancreas | test far | endocrine gland |
| ENCSR006NBV | upper lobe of left lung | tissue | lung | test near | lung |
| ENCSR029VOE | upper lobe of left lung | tissue | lung | test near | lung |
| ENCSR568WIC | upper lobe of left lung | tissue | lung | test near | lung |
| ENCSR971BUM | upper lobe of left lung | tissue | lung | test near | lung |

| annotation set | term name | classification | organs | partition | looo group |
|---|---|---|---|---|---|
| ENCSR513XAC | uterus | tissue | uterus | test near | uterus |
| ENCSR340IGW | vagina | tissue | vagina | train/val | vagina |
| ENCSR674DOV | vagina | tissue | vagina | train/val | vagina |

**Supplementary Table 2 -** Tuned hyperparameters of RNA kNN and the metadata vote for each channel, with inner leave-one-term-out MCC.

| channel | knn k | knn tau | knn theta | knn inner loto mcc | metadata theta | metadata inner loto mcc | oracle theta |
|---|---|---|---|---|---|---|---|
| PLS | 40 | 0.1 | 0.44 | 0.8474 | 0.52 | 0.8279 | 0.44 |
| ELS | 40 | 0.1 | 0.32 | 0.5299 | 0.52 | 0.474 | 0.28 |
| CTCF | 40 | 0.1 | 0.34 | 0.5848 | 0.28 | 0.548 | 0.34 |
| CA | 20 | 0.1 | 0.42 | 0.6386 | 0.52 | 0.5937 | 0.38 |

**Supplementary Table 3 -** Per-set MCC of every predictor in every scheme (machine-readable). Provided as a separate spreadsheet (Supplementary_Table_3_per_set_mcc.xlsx) because of its size.

**Supplementary Table 4 -** Robustness of the RNA kNN advantage. Term-averaged MCC and bp-weighted average precision (AP) of RNA kNN, the prior, permuted kNN and the oracle bound in LOTO, donor-excluded LOTO and LOTO restricted to sets never used for tuning, with hierarchical-bootstrap differences (95% percentile intervals, two-sided p). LOTO: 162 sets, 64 terms, mean pool 146 sets. LOTO-donor: as LOTO, but the pool also excludes sets sharing a donor with the held-out sets (mean pool 131). LOTO-untuned: LOTO results for the 47 sets (22 terms) of the test_near and test_far partitions, which were never used for tuning. AP is shown for ELS and CA only, because one set has no PLS or CTCF elements; the oracle has no continuous score.

| scheme | channel | metric | kNN | prior | perm. kNN | oracle | kNN − prior (95% CI) | p | kNN − oracle (95% CI) | p |
|---|---|---|---|---|---|---|---|---|---|---|
| LOTO | PLS | MCC | 0.869 | 0.841 | 0.829 | 0.843 | 0.028 (0.021 to 0.035) | $<0.0001$ | 0.026 (0.019 to 0.033) | $<0.0001$ |
| LOTO | ELS | MCC | 0.565 | 0.463 | 0.420 | 0.465 | 0.101 (0.077 to 0.125) | $<0.0001$ | 0.099 (0.075 to 0.124) | $<0.0001$ |
| LOTO | ELS | AP | 0.609 | 0.493 | 0.435 | | 0.115 (0.092 to 0.139) | $<0.0001$ | | |
| LOTO | CTCF | MCC | 0.627 | 0.553 | 0.514 | 0.549 | 0.074 (0.053 to 0.095) | $<0.0001$ | 0.078 (0.054 to 0.102) | $<0.0001$ |
| LOTO | CA | MCC | 0.671 | 0.583 | 0.550 | 0.589 | 0.088 (0.064 to 0.111) | $<0.0001$ | 0.081 (0.058 to 0.106) | $<0.0001$ |
| LOTO | CA | AP | 0.755 | 0.677 | 0.609 | | 0.078 (0.055 to 0.101) | $<0.0001$ | | |
| LOTO-donor | PLS | MCC | 0.863 | 0.838 | 0.826 | 0.843 | 0.025 (0.018 to 0.032) | $<0.0001$ | 0.020 (0.012 to 0.027) | $<0.0001$ |

| scheme | channel | metric | kNN | prior | perm. kNN | oracle | kNN − prior (95% CI) | p | kNN − oracle (95% CI) | p |
|---|---|---|---|---|---|---|---|---|---|---|
| LOTO-donor | ELS | MCC | 0.545 | 0.450 | 0.406 | 0.465 | 0.095 (0.069 to 0.120) | <0.0001 | 0.080 (0.055 to 0.104) | <0.0001 |
| LOTO-donor | ELS | AP | 0.587 | 0.479 | 0.419 | | 0.107 (0.083 to 0.132) | <0.0001 | | |
| LOTO-donor | CTCF | MCC | 0.605 | 0.540 | 0.512 | 0.549 | 0.064 (0.042 to 0.086) | <0.0001 | 0.056 (0.029 to 0.083) | <0.0001 |
| LOTO-donor | CA | MCC | 0.652 | 0.576 | 0.542 | 0.589 | 0.076 (0.051 to 0.100) | <0.0001 | 0.063 (0.037 to 0.089) | <0.0001 |
| LOTO-donor | CA | AP | 0.737 | 0.666 | 0.593 | | 0.072 (0.048 to 0.096) | <0.0001 | | |
| LOTO-untuned | PLS | MCC | 0.904 | 0.873 | 0.859 | 0.875 | 0.031 (0.020 to 0.042) | <0.0001 | 0.029 (0.018 to 0.040) | <0.0001 |
| LOTO-untuned | ELS | MCC | 0.593 | 0.482 | 0.442 | 0.486 | 0.112 (0.082 to 0.144) | <0.0001 | 0.107 (0.079 to 0.139) | <0.0001 |
| LOTO-untuned | ELS | AP | 0.627 | 0.506 | 0.447 | | 0.121 (0.089 to 0.156) | <0.0001 | | |
| LOTO-untuned | CTCF | MCC | 0.673 | 0.607 | 0.565 | 0.606 | 0.066 (0.033 to 0.097) | <0.0001 | 0.066 (0.030 to 0.102) | <0.0001 |
| LOTO-untuned | CA | MCC | 0.709 | 0.613 | 0.577 | 0.618 | 0.096 (0.064 to 0.132) | <0.0001 | 0.091 (0.059 to 0.126) | <0.0001 |
| LOTO-untuned | CA | AP | 0.787 | 0.695 | 0.636 | | 0.093 (0.062 to 0.126) | <0.0001 | | |

### Supplementary Note 1 - Incorrect Conv1d input gradients on the PyTorch MPS backend

**Summary.** With PyTorch 2.2 on Apple silicon (Metal Performance Shaders backend, MPS), the backward pass of `torch.nn.Conv1d` returned incorrect gradients with respect to its input whenever the incoming gradient tensor was non-contiguous. In our model this happens after a transpose that follows the $1 \times 1$ convolution heads and the convolutional patch-embedding stem. Training on MPS therefore diverged or stalled, although forward outputs were correct.

**How it was found.** Training on MPS reached a gradient norm of 0.19, compared with 2.32 on CPU for identical weights and batches, and then diverged. We registered backward hooks on every module and compared CPU and MPS tensors. Gradients arriving at the output of the conditional head agreed to within $10^{-6}$, but gradients leaving its input differed with a relative error of 1.4. A minimal test (random input, `Conv1d`, output transposed, backward with a non-contiguous upstream gradient) reproduced the discrepancy. Making the upstream gradient contiguous removed it.

**Fix.** We wrap the affected outputs in an identity autograd function whose backward pass returns `grad_output.contiguous()`. With this wrapper, gradients of all three encoders used in this work (one-hot, a small transformer, and the convolutional-stem transformer) match CPU to a relative error below $10^{-3}$. A unit test (`tests/test_model_metrics.py::test_mps_gradients_match_cpu`) is skipped when

MPS is unavailable.

**Two pitfalls we encountered while diagnosing it.** Dropout in the prompt encoder makes CPU/MPS comparisons invalid unless it is disabled; and weights must be initialised once and copied to both devices, rather than seeded separately on each.

**Relevance.** All pilot models in this work were trained after the fix. Users training convolutional heads on MPS with PyTorch 2.2 should apply the same wrapper or verify gradients against CPU.
